# Retinal organoid model of Oxygen-Induced Retinopathy

**DOI:** 10.64898/2026.12.10.773116

**Authors:** Hyungryun Jang, Ashwin Chandra, Cade Joseph Novara, Votteysreyleakkhena Kong, Charandeep Singh

**Affiliations:** Department of Ophthalmology and Tufts Center for Vision Research, Tufts Medical Center, Boston, MA 02111, USA; Tufts University School of Medicine, Boston, MA 02111, USA; Program in Pharmacology and Drug Development, GSBS, Tufts University-Boston Campus, Boston, MA 02111, USA

## Abstract

Retinopathy of prematurity (ROP) is a leading cause of childhood blindness. It is a biphasic disease: phase I is caused by hyperoxic exposure, followed by phase II, which is caused by subsequent normoxic exposure of infants in neonatal intensive care units. Although treatments exist to prevent exacerbation of the neovascular phenotype in phase II of ROP, no treatments are yet available for early phase I, when pathology begins. Mouse and rat models of oxygen-induced retinopathy (OIR) recapitulate both phase I and phase II; however, both models lack throughput and are hard to genetically manipulate. Here, we established a mouse embryonic stem cell-derived retinal organoid model to investigate how hyperoxia affects retinal development. We compared two hyperoxic exposure windows and found that exposure to 75% oxygen reduced *Vegfa* expression at both developmental stages, whereas significant changes in secreted VEGFA were observed only following later exposure. Transcriptomic analysis further revealed changes in hypoxia signaling, glycolysis, and mTORC1-associated pathways at both stages, accompanied by reduced *Ndufa4l2* expression. These findings show that retinal organoids exhibit distinct molecular responses to hyperoxia by developmental stage. This animal-free model provides a complementary, genetically tractable platform to investigate hyperoxia-induced molecular changes in neuronal-glial-rich retinal organoids and evaluate potential therapeutic targets relevant to early ROP.

## Introduction

Retinopathy of prematurity (ROP) is a retinal neuronal-glial-vascular disease caused by hyperoxic supplementation of prematurely born infants that cannot maintain PO_2_ levels commensurate with those of full-term infants. Despite tighter regulations on oxygen administration in the NICU, the incidence of ROP nearly doubled from 2003 to 2019, indicating a gap in our understanding of disease pathogenesis. Murine models of oxygen-induced (OIR) have historically been used to replicate ROP and other pathological retinal angiogenic diseases, such as Diabetic Retinopathy.

The two primary models in question are the Rat Model of OIR as articulated by John S. Penn ^1^, and the Mouse Model of OIR as articulated by Lois E. Smith ^2^. The Rat OIR model uses alternating hyperoxia (50% oxygen)/hypoxia(10% oxygen) cycles to induce vaso-obliteration in Sprague-Dawley rats by P14, followed by room air oxygen from P14-P20, which starts the neovascularization of retinal blood vasculature ^1^. The mouse OIR model uses C57BL/6J mice at 75% oxygen throughout P7-P12, inducing vaso-obliteration, and is brought to room air from P12-P17, causing retinal neovascularization^2^. Both models are highly reproducible, allowing OIR to occur when the conditions of each model are met^3^. However, the biggest shortcoming of animal models is the difficulty of preparing genetically manipulated strains and performing high-throughput studies. Moreover, teasing apart neuronal-glial biochemical changes from vascular and systemic changes in animal models, where systemic factors confound retinal readouts, is much more difficult than in ex vivo/in vitro systems.

Organoid models overcome these shortcomings. Pioneering work on organoids, specifically retinal organoids, began with the Yoshiki Sasai’s laboratory and David Gamm’s laboratory, which first successfully generated retinal organoids from mouse embryonic stem cells. Specifically, retinal organoids have been shown to contain major retinal cell types, including rod and cone photoreceptors, astrocytes, and Müller glia, arranged in a laminated architecture that mirrors the layered structure of the native retina^4^. This is true of the streamlined, optimized protocol developed by Manuela Völkner, which, with a few adjustments, was used to generate mouse retinal organoids^5,6^. Here, we aimed to establish mouse embryonic stem cell (mESC)-derived retinal organoids as another valid model for recapitulating ROP, one with greater potential for genetic manipulation, able to undergo experimentation at a higher throughput, and helping reduce animal use in ROP research.

In this study, we first developed a mESC-derived retinal organoid model of OIR (RO-OIR) to investigate the effects of hyperoxia on the developing retina. We evaluated two different windows of hyperoxic exposure and examined changes in VEGFA expression and secretion, as well as global gene expression profiles. Our goal was to characterize hyperoxia-induced molecular responses at different developmental stages and establish a genetically tractable and high-throughput retinal organoid OIR platform.

## Results

### 1. Generation and characterization of mouse ESC-derived retinal organoids (MROs)

Here, using a modified version of Völkner et al. (2021)^6^ retinal organoid model protocol, we developed retinal organoids in individual wells of non-sticky Nunclon Sphera 96-well plates starting from the mouse embryonic stem cell line E14Tg2a.4^7^. Retinal organoids cultured without trisection with Smoothened Agonist (SAG) supplementation maintained retinal epithelia structure and kept growing over a span of 31 days as seen in brightfield microscopic images (Fig. 1a). To characterize retinal cell differentiation and pattern, immunohistochemical analyses were performed on organoid sections collected on days 26 and 31. On day 26, retinal organoid sections showed more dispersed labeling for photoreceptors and glial cells (Fig. 1b), which appeared similar to the labeling seen in organoids harvested on day18 (Fig. S1). In contrast, on day31, photoreceptors labeled the outer nuclei in the retinal organoid, mimicking outer nuclear layer-like patterning seen in the mammalian retina and glial cell types showed labeling that overlapped some portion of the outer nuclear layer and additionally colocalized with nuclei towards the inner region of the organoid section (Fig. 1c and 1d).

**Figure 1.**
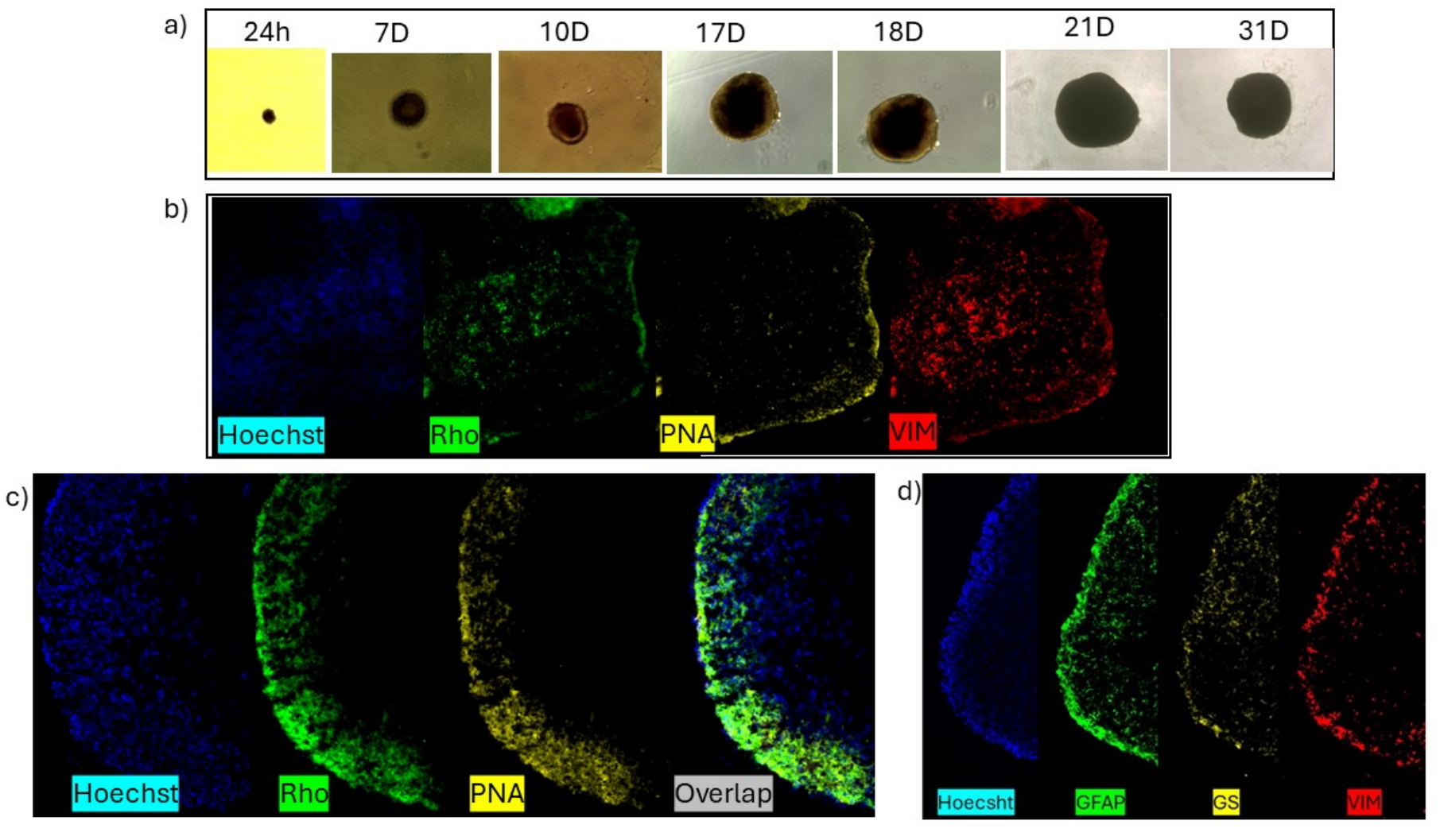
Differentiation of Mouse embryonic stem cells into mature mouse retinal organoids (MROs) in a single dish. a) Phase contrast bright-field images show stages of organoid differentiation, with a halo seen until differentiation day 18, indicating retinal epithelia of MROs that became denser over time. b) at T1, retinal organoids can be seen having a scattered presence of photoreceptors (Rho and PNA labeling) and glial cells (VIM). c) at T2, retinal organoids showed better patterning of different cell layers, with two nuclear layers, photoreceptors co-localized to the outer nuclear layer (Rho and PNA labeling) and d) glial cells co-localized to the inner nuclear layer (GFAP, GS, VIM). Legends: Rho-Rhodopsin (Rods), PNA-Peanut agglutinin (Cones), VIM-Vimentin (Müller cells), GS-glutamine synthetase (Müller cells), GFAP-Glial fibrillary acidic protein (Glial cell marker), Hoechst-nuclear stain.

### 2. Hyperoxia alters vascular endothelial growth factor A (VEGFA) secretion in a developmental stage-dependent manner in MROs

Since there is no established mouse retinal organoid model of oxygen-induced retinopathy (RO-OIR), we tried two different hyperoxic exposure timelines, either from day 21 to day 26 (T1) or day 26 to day 31 (T2) (Fig. 2a). We tested these two points to evaluate which timeline results in mimicking the OIR phenotype that closely resembles the animal retinal oxygen-induced retinopathy model. Organoids were placed in normoxia (40% oxygen) or hyperoxia (75% oxygen) on day 21 or day 26 and maintained in the respective condition for 5 days before harvesting for downstream processing (Fig. 2 a). We first looked at the VEGFA levels, one of the most studied growth factors that is downregulated in phase I and upregulated in phase II of human ROP and the mouse model of OIR^8,9^. Hyperoxic exposure of retinal organoids resulted in downregulation of *Vegfa* transcripts in the T1 (Fig. 2b) and T2 (Fig. 2c) organoids. However, VEGFA released in the media showed significant changes only in the T2 organoids (Fig. 2d). T1 organoids showed lower total VEGFA in the spent media and showed non-significant changes in media VEGFA secretion levels. Together, these findings suggest that the timing of hyperoxic exposure influences the extent to which changes in *Vegfa* transcript levels are reflected in VEGFA secretion, with T2 providing a more pronounced secretory response.

**Figure 2.**
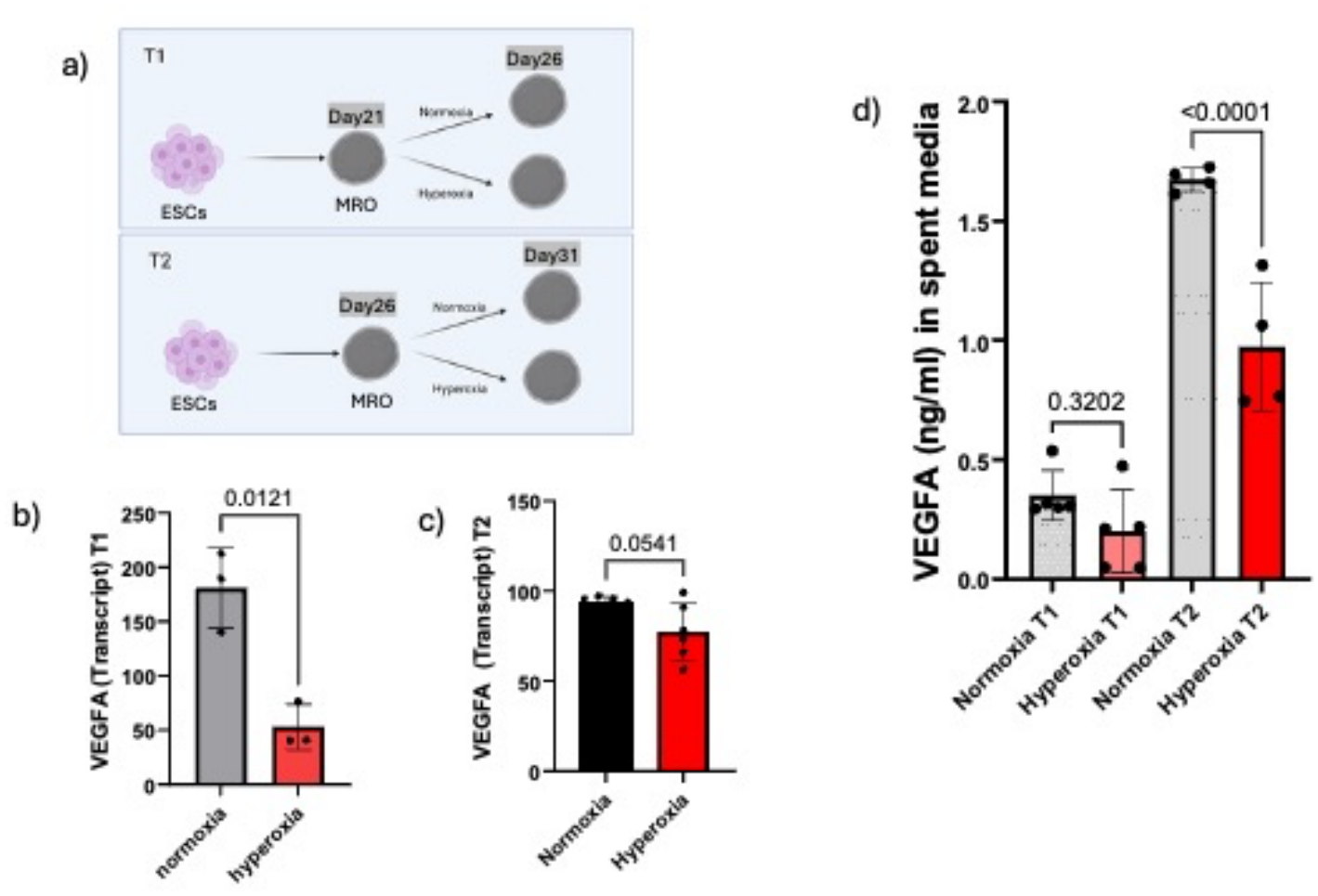
Two different hyperoxic treatments of organoids indicated different levels of VEGFA production. a) Two different time windows of MRO exposure to hyperoxia or normoxia were tested, T1-from day 21 to day 26, and T2, from day 26 to day 31. *Vegfa* transcript levels in b) T1 and c) T2 showed statistically significant downregulation in hyperoxia. d) ELISA analysis of spent media showed higher production of VEGFA at T2 compared with T1 and showed significant downregulation of VEGFA secretion in hyperoxic conditions.

### 3. Transcriptomic profiling reveals hyperoxia-associated suppression of oxygen-responsive and metabolic pathways in MROs

To characterize broader molecular responses to hyperoxia, we performed bulk RNA sequencing on retinal organoids collected after T1 and T2 exposures. Differential gene expression analysis revealed distinct transcriptional responses depending on the developmental stage at which hyperoxia was initiated. Volcano plot analysis showed downregulation of 57 genes and no upregulated genes in hyperoxia conditions at T1. In contrast, volcano plot analysis of T2 time-point RNA-seq data showed upregulation of 10 genes and downregulation of 32 genes in response to hyperoxia. Pathway enrichment analysis identified pathways relevant to OIR; for example, the top pathway hit showed enrichment for downregulation of hypoxia signaling under hyperoxic conditions (Fig. 3a). Both T1 and T2 showed downregulation of glycolysis under hyperoxia, another pathway known to be under HIF-1α control in neuro-glial retina. HIF-1α stabilization has been shown to enhance glycolytic activity in primary retinal Müller glial cells while reducing glycolytic reserve, indicating limited metabolic flexibility.^10^ Astrocyte and Müller cell HIF-1α activity is known to be important for VEGFA secretion and vascular development^11^. Another important pathway that was downregulated under hyperoxic conditions in both T1 and T2 samples was mTORC1, which controls metabolic changes to adapt to various stressors^12,13^.The top 10 pathways that changed between normoxic and hyperoxic retinal organoids at T1 and T2 are depicted in Figure 3b and 3d.

**Figure 3.**
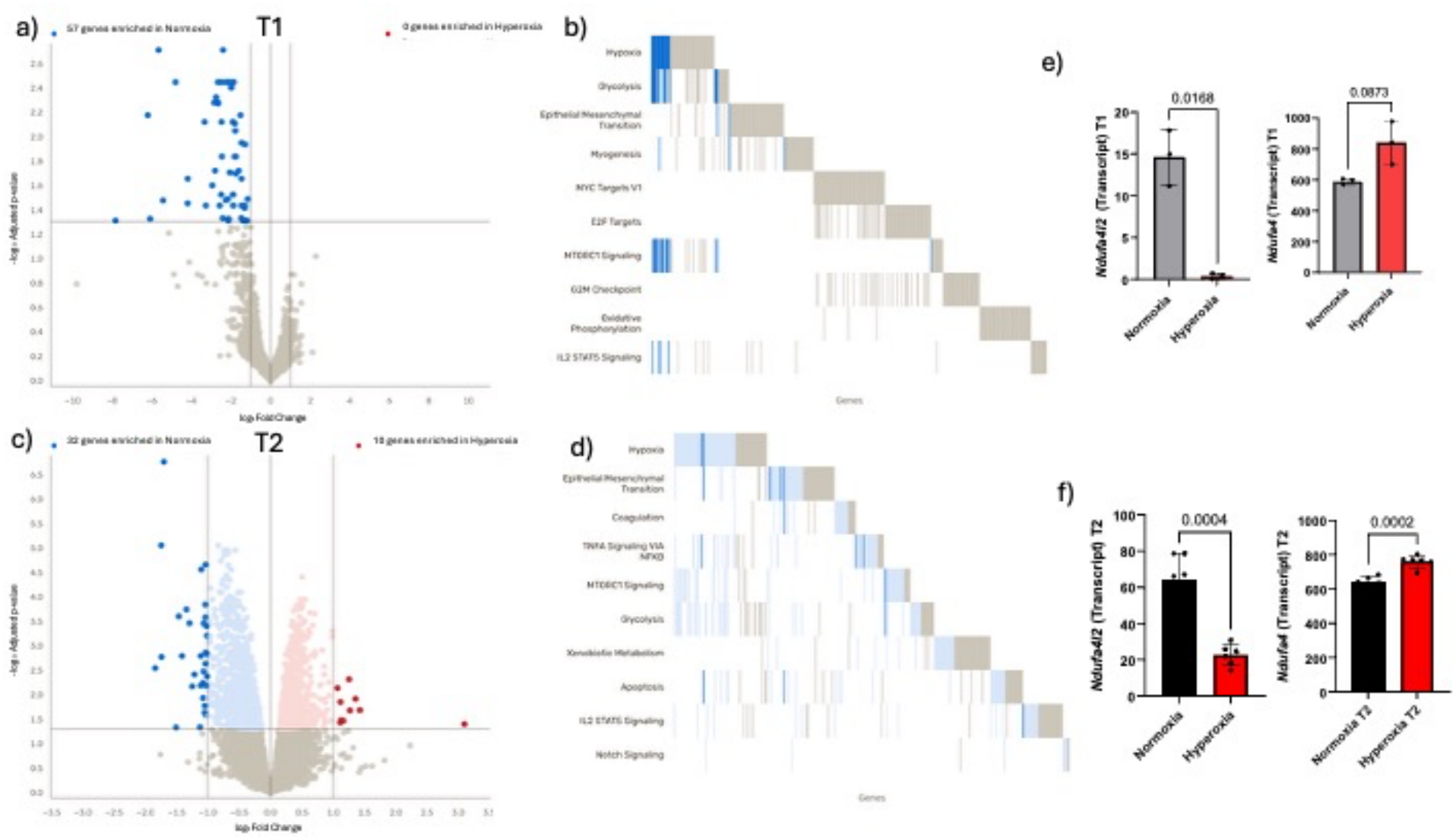
RNA-seq analysis of retinal organoids shows changes in response to hyperoxia compared with normoxia. Volcano plots representing RNAseq changes in response to hyperoxia at a) T1 and b) T2. Pathway enrichment analysis of RNAseq data at b) T1 and d) T2. *Ndufa4l2* and *Ndufa4* at e) T1 and f) T2

**Figure 4.**
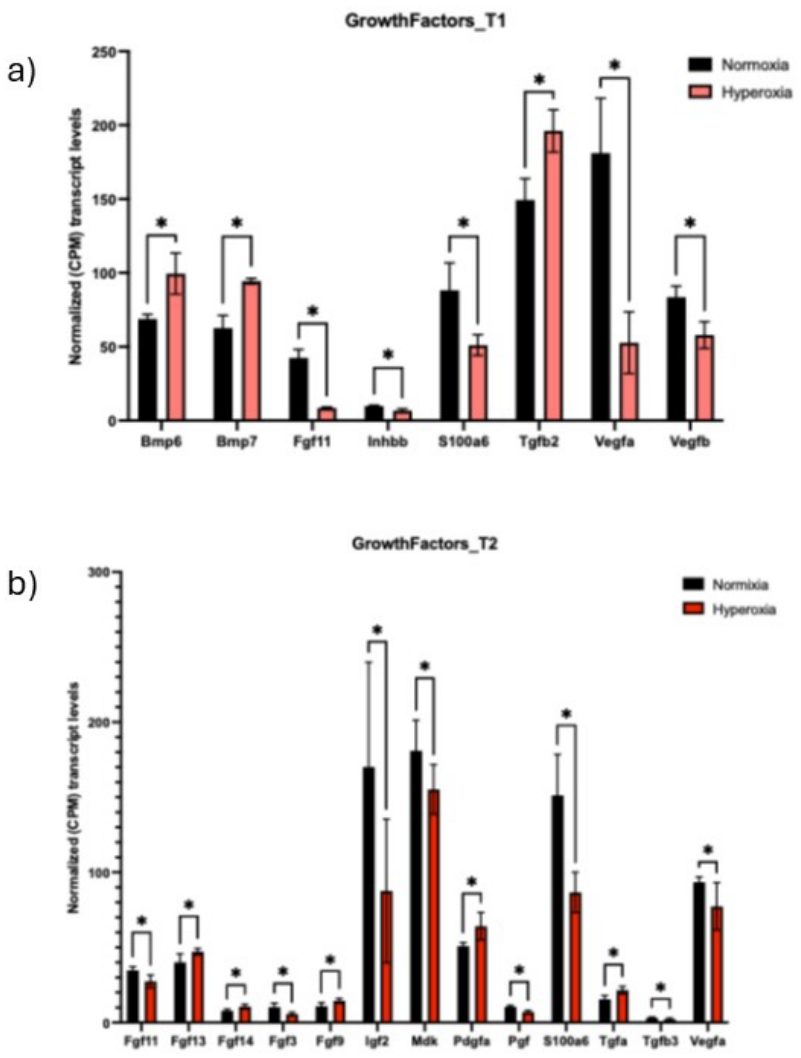
Growth factor prolife. Growth factor transcript levels were plotted for a) T1 and b) T2.

### 4. Hyperoxia suppresses Ndufa4l2 expression and alters retinal growth factor-associated transcriptional profiles

We also examined the mitochondrial protein NDUFA4L2, whose function we recently identified in the phase I of the mouse model of OIR^14^. Because our single-cell analysis of a previously published dataset indicated that NDUFA4L2 is also expressed in Müller cells, albeit at lower levels than in endothelial cells and pericytes, we also examined its expression in a retinal organoid model. *Ndufa4l2* was downregulated in hyperoxia at both T1 (Fig. 3e) and T2 (Fig. 3f), with upregulation of its paralog *Ndufa4* only at T2. Ndufa4l2 levels were consistent with our findings in the mouse OIR model and further validated our mouse RO-OIR model. We also examined transcript levels of growth factor profiles in organoids exposed to hyperoxia or normoxia at both time points. *Vegfa*, *S100a6* and *Fgf11* were statistically significantly changed between normoxia and hyperoxia, both at T1 and T2. Moreover, many growth factors observed at T2 showed consistent changes with previously known targets in OIR, including placental growth factor (*Pgf)*, platelet-derived growth factor subunit A (*Pdgfa)*, and insulin-like growth factor 2 (*Igf2)*. Previous studies have implicated PGF in OIR-associated vascular pathology, demonstrated increased retinal IGF-2 expression during the neovascularization phase of OIR, and identified PDGF-A as a regulator of immature retinal astrocytes and vascular development ^15-17^. These findings suggest T2 is the right time window to study OIR-relevant changes in the RO-OIR model.

## Discussion

In this study, we established a RO-OIR model to investigate retinal responses to hyperoxia. The organoids developed retinal epithelial structures and showed age-dependent organization of photoreceptor-associated staining, supporting their use for investigating selected aspects of retinal development in vitro ^5,18,19^.

Hyperoxia exposure altered the expression of *Vegfa* and several genes associated with retinal development and growth factor signaling. The reduction in *Vegfa* expression is consistent with the established role of oxygen-dependent VEGF suppression during the vaso-obliterative phase I of ROP and mouse OIR ^8,9,20^. Importantly, the developmental timeline established for MROs provides a useful reference for interpreting our exposure windows in the context of in vivo retinal development. Völkner et al. ^6^demonstrated that the developmental and maturation stages of MROs correspond approximately to those of the postnatal mouse retina, with postnatal day 7 (P7) retinal development aligning with approximately day 20–day 26 organoids and P12 corresponding to early day 30 organoids. Thus, our T1 (day 21–day 26) and T2 (day 26–day 31) exposure windows encompass developmental stages relevant to the early postnatal mouse retina during the period modeled by OIR. Notably, the later exposure window (T2) produced a broader transcriptional response, including changes in *Pgf*, *Pdgfa*, and *Igf2*. These genes encode growth factors involved in retinal development and vascular regulation. PlGF, encoded by *Pgf*, belongs to the VEGF family and has been implicated in OIR-associated vascular pathology^15^. IGF-2, encoded by *Igf2*, is involved in retinal development and has been reported to increase during the neovascularization phase of OIR^16^. PDGF-A, encoded by *Pdgfa*, contributes to retinal astrocyte development and vascular regulation, with studies demonstrating its involvement in astrocyte-associated responses during OIR ^17^. Together, these findings highlight the potential relevance of altered *Pgf*, *Pdgfa*, and *Igf2* expression to growth factor-associated responses in developing retinal organoids exposed to hyperoxia.

Transcriptomic analysis further revealed changes in pathways associated with hypoxia signaling, glycolysis, and mTORC1 signaling, together with reduced Ndufa4l2 expression in both exposure windows. These findings suggest that sustained hyperoxia alters oxygen-responsive and metabolic gene programs in developing retinal tissue. HIF-1α is an important regulator of cellular adaptation to oxygen availability and controls the expression of genes involved in glucose transport and glycolysis. In retinal Müller glial cells, HIF-1α stabilization has been shown to enhance glycolytic activity, highlighting its role in regulating retinal cell metabolism^10^. In addition, mTORC1 integrates growth factor, nutrient, and stress signals to regulate cellular metabolism and growth ^12,13^. The changes in these pathways may therefore reflect metabolic adaptation to sustained hyperoxia during retinal development. Given our previous finding that NDUFA4L2 regulates metabolic adaptation and migration in retinal endothelial cells, further investigation of its function in retinal organoids may provide insight into the metabolic responses of developing retinal cells to hyperoxia.^14^

An important advantage of this RO-OIR model is its potential for genetic manipulation before retinal differentiation. ESCs can be expanded and genetically modified before organoid generation, providing an opportunity to investigate gene function in a three-dimensional retinal context^5,19^. This feature could facilitate CRISPR-Cas9-based loss-of-function or gain-of-function studies, including pooled screening approaches to identify genes that regulate cellular survival and stress responses during hyperoxia exposure. Retinal organoids have also been shown to support CRISPR-Cas9-mediated gene editing, with editing outcomes that can more closely reflect those observed in vivo than those in conventional cell lines^21^.In addition, retinal organoids have been proposed as platforms for high-throughput drug discovery and preclinical evaluation, supporting their potential application in parallel testing of candidate genes, experimental conditions, and therapeutic compounds ^22^. Together, these features may enable candidate prioritization in a controlled in vitro environment before further validation in animal models.

A major limitation of the current RO-OIR model is the absence of functional vascular network, which prevent it from reproducing key vascular features of OIR, including vaso-obliteration and subsequent pathological neovascularization. Future studies could address this limitation by incorporating vascular components into the organoid system. One promising approach is to generate vascularized MROs through co-differentiation or co-culture with vascular endothelial cells and pericytes, an approach that has recently been demonstrated in human retinal organoids and shown to produce vascular-like structures within the organoids ^23,24^. Alternatively, MROs could be co-cultured in close proximity to primary retinal endothelial cells within an extracellular matrix to investigate reciprocal paracrine signaling and endothelial responses to organoid-derived factors. A complementary approach would be to combine MRO spent medium or MROs directly with mouse aortic rings embedded in a collagen matrix to assess their effects on vascular sprouting, branching, and remodeling^25^.Although the aortic ring assay does not reproduce retinal-specific vasculature, it could provide a useful initial functional readout of the angiogenic activity of organoid-derived signals. Ultimately, integrating a vascular component with the current hyperoxia-exposed MROs, followed by a return to a lower-oxygen environment, may provide a more comprehensive in vitro model for investigating both oxygen-induced vaso-obliteration and subsequent pathological neovascularization associated with ROP and OIR.

In conclusion, we established the RO-OIR model to investigate the effects of hyperoxia during retinal development. Our findings demonstrate that hyperoxia reduces *Vegfa* expression and alters VEGFA secretion in a developmental stage-dependent manner, accompanied by distinct transcriptional responses across exposure windows. This model recapitulates the neuronal-glial changes seen in ROP or OIR and provides a complementary platform for investigating hyperoxia-associated molecular changes in the neuronal-glial components of the retina.

## Materials and Methods

### Mouse Embryonic Stem Cell (ESC) Culture

Mouse embryonic stem cells (E14Tg2a.4) were maintained in T25 flasks coated with Cultrex UltiMatrix Reduced Growth Factor (RGF) Basement Membrane Extract (R&D Systems, Minneapolis, MN, USA; Cat. No. BME001-10). Cells were cultured in 5 mL of mouse ESC medium consisting of GMEM supplemented with 15% ESC-grade fetal bovine serum (FBS; Thermo Fisher Scientific), 1× GlutaMAX, 1× sodium pyruvate, 1× non-essential amino acids (NEAA), 1× penicillin–streptomycin, 0.1 mM 2-mercaptoethanol, and leukemia inhibitory factor (LIF; 1,000 U/mL). The complete medium was prepared using the component volumes listed in Table 1.

**Table 1.** Materials and Reagents for Medium Preparation.

| **Mouse ESC Medium** |  |  |
| Final volume: 50 mL |  |  |
| Component | Volume | Final Concentration |
|---|---|---|
| GMEM (Fisher Scientific, Cat. No. 11-710-035) | 40.5 mL | - |
| ESC-FBS (Thermo Fisher Scientific, Cat. No. 16141002) | 7.5 mL | 15% |
| GlutaMAX, 100x (Thermo Fisher Scientific, Cat. No. 35050061) | 500 μL | 1x |
| Sodium pyruvate, 100x (Thermo Fisher Scientific, Cat. No. 11360070) | 500 μL | 1x |
| NEAA, 100x ( Thermo Fisher Scientific, Cat. No. 11140050) | 500 μL | 1x |
| Penicilin/Streptomycin, 100x (Thermo Fisher Scientific, Cat. No. 15140122) | 500 μL | 1x |
| 0.1 M 2-mercaptoethanol in PBS (Sigma-Aldrich, Cat. No. M3148) | 50 μL | 1x |
| LIF, 10^6 U/mL stock (Thermo Fisher Scientific, Cat. No. 250-02-100UG) | 50 μL | 10^3 U/mL |
| **Retinal Differentiation Medium (RDM)** | Day 0-7 |  |
| Final volume: 50 mL |  |  |
| Component | Volume | Final Concentration |
| GMEM | 47.7 mL | - |
| ESC-FBS | .75 mL | 1.5% |
| Sodium pyruvate, 100x | 500 μL | 1x |
| NEAA, 100x | 500 μL | 1x |
| Penicilin/Streptomycin, 100x | 500 μL | 1x |
| 0.1 M 2-mercaptoethanol in PBS | 50 μL | 1x |
| **Retinal Maturation Medium 1 (RMM-1)** | Day 7-10 |  |
| Final volume: 50 mL |  |  |
| Component | Volume | Final Concentration |
| DMEM/F12 with GlutaMAX (Gibco, | 49 mL | - |
| Thermo Fisher Scientific, Cat. No. 10565018) |  |  |
| N2 Supplement, 100x (Thermo Fisher Scientific, Cat. No. 17502-048) | 0.5 mL | 1x |
| Penicillin/Streptomycin, 100x | 0.5 mL | 1x |
| **Retinal Maturation Medium 2 + EC23** | Day 10-14 |  |
| Final volume: 50 mL |  |  |
| Component | Volume | Final Concentration |
| DMEM/F12 with GlutaMAX | 44 mL | - |
| N2 Supplement, 100x | 0.5 mL | 1x |
| Penicillin/Streptomycin, 100x | 0.5 mL | 1x |
| ESC-grade FBS | 5 mL | 10% |
| EC23 1mM stock (STEMCELL Technologies, Cat. No. 73104) | 15 μL | 0.3 μM |
| **Retinal Maturation Medium 2 + SAG** | Day 14-21 |  |
| Final volume: 50 mL |  |  |
| Component | Volume | Final Concentration |
| DMEM/F12 with GlutaMAX | 44 mL | - |
| N2 Supplement, 100x | 0.5 mL | 1x |
| Penicillin/Streptomycin, 100x | 0.5 mL | 1x |
| ESC-grade FBS | 5 mL | 10% |
| SAG 1mM stock (MedChemExpress, Cat. No. HY-12848-100mg) | 12.5 μL | 0.25 μM |
| **Retinal Maturation Medium 2** | Day 21+ |  |
| Final volume: 50 mL |  |  |
| Component | Volume | Final Concentration |
| DMEM/F12 with GlutaMAX | 44 mL | - |
| N2 Supplement, 100x | 0.5 mL | 1x |
| Penicillin/Streptomycin, 100x | 0.5 mL | 1x |
| ESC-grade FBS | 5 mL | 10% |

### Mouse Retinal Organoid (MRO) Culture and Hyperoxia Exposure

MROs were generated using a modified version of the protocol described by Völkner et al.^6^. Briefly, mESCs were dissociated into single cells using TrypLE Express Enzyme (1×, no phenol red; Thermo Fisher Scientific, Waltham, MA. USA; Cat. No. 12604021) and seeded at a density of 6,000 cells per well in 96-well Nunclon Sphera microplates (round-bottom; Thermo Fisher Scientific, Cat. No. 174925). Organoids were maintained in these plates throughout the differentiation and maturation process. The differentiation protocol was modified by omitting the organoid trisection step on day 10 and incorporating Smoothened Agonist (SAG) treatment from days 15 to 21.

The culture medium was sequentially changed according to the stage of differentiation. From days 0 to 7, organoids were cultured in retinal differentiation medium (RDM), consisting of GMEM supplemented with 1.5% ESC-grade FBS, 1× sodium pyruvate, 1× NEAA, 1× penicillin–streptomycin, and 0.1 mM 2-mercaptoethanol. From days 7 to 10, organoids were maintained in retinal maturation medium 1 (RMM-1), consisting of DMEM/F12 with GlutaMAX supplemented with 1× N2 and 1× penicillin–streptomycin. From days 10 to 14, organoids were cultured in retinal maturation medium 2 (RMM-2) supplemented with 10% ESC-grade FBS and 0.3 μM EC23. From days 15 to 21, organoids were maintained in RMM-2 supplemented with 0.25 μM SAG. From day 21 onward, organoids were maintained in RMM-2 without additional EC23 or SAG. All medium was prepared using the component volumes listed in Table 1.

Each organoid was maintained in a final volume of 200 μL per well. During medium changes, 100 μL of the existing medium was removed and replaced with 100 μL of fresh medium appropriate for the corresponding differentiation stage. Beginning on day 7, organoids were maintained under 40% O₂. For hyperoxia experiments, organoids were exposed to 75% O₂ for 5 days. In the first exposure window (T1), hyperoxia exposure was initiated on day 21, while control organoids remained at 40% O₂. In the second exposure window (T2), exposure was initiated on day 26. Following 5 days of exposure, organoids were collected for RNA sequencing, VEGFA enzyme-linked immunosorbent assay (ELISA), or OCT embedding for subsequent histological analysis.

### MRO Cryosectioning and Immunohistochemistry

MROs were collected using cut 1-mL pipette tips to minimize mechanical damage and washed in phosphate-buffered saline (PBS; Thermo Fisher Scientific, Waltham, MA, USA; Cat. No. 10010049) for 5 min at room temperature (RT). Organoids were fixed in 4% paraformaldehyde (PFA; Boston BioProducts, Milford, MA, USA; Cat. No. BM-155-500 ml) for 30 min at RT, washed with PBS, and cryoprotected by sequential incubation in 10%, 30%, and 50% sucrose (Sigma-Aldrich, St. Louis, MO, USA; Cat. No. S5016-500G) in PBS for 1 h at RT, 3 h at RT, and overnight at 4°C, respectively.

For cryoembedding, organoids were transferred into Tissue-Tek cryomolds (10 × 10 × 5 mm; Sakura Finetek USA, Torrance, CA, USA; Cat. No. 4565) containing PolyFreeze tissue freezing medium (Polysciences, Inc., Warrington, PA, USA; Cat. No. 19636-4) and carefully positioned to avoid air bubbles. The molds were immediately frozen on dry ice, and the embedded tissue blocks were stored at −80°C until sectioning. Before sectioning, OCT blocks were equilibrated at −20°C for at least 1 h. Cryosections were prepared using a Leica cryostat (Leica Microsystems, Wetzlar, Germany) maintained at −20°C, with a section thickness of 10 μm, using microtome blades (Fisher Scientific, Pittsburgh, PA, USA; Cat. No. 50-269-01). Sections were collected onto Superfrost Plus microscope slides (Fisher Scientific, Cat. No. 22037246), with approximately six sections mounted per slide. Section quality was assessed using a brightfield microscope, and slides were stored at −80°C until immunostaining.

For immunohistochemistry, slides were allowed to equilibrate and dry at RT for 1 h, and hydrophobic barriers were drawn around the tissue sections using an ImmEdge hydrophobic barrier PAP pen (Vector Laboratories, Newark, CA, USA; Cat. No. H-4000). Sections were post-fixed with 4% PFA (Boston BioProducts) for 5 min at RT, followed by three washes with Tris-buffered saline containing 0.1% Tween-20 (TBST) for 5 min each. TBST was prepared using 1× Tris-buffered saline (TBS; prepared from 20× TBS, Cat. No. BM-300X-1L) supplemented with 0.1% Tween-20. Nonspecific binding was blocked by incubating sections overnight at 4°C in a humidified chamber with blocking buffer consisting of 3% bovine serum albumin (BSA; Sigma-Aldrich, Cat. No. 10735078001) and 0.2% Triton X-100 (Sigma-Aldrich, Cat. No. T8787-50 ml) in 1× TBS.

Following blocking, sections were incubated overnight at 4°C with primary antibodies diluted in blocking buffer. Primary antibodies included goat polyclonal anti-vimentin (Invitrogen, Thermo Fisher Scientific, Cat. No. PA5-142829), rabbit monoclonal anti-glutamine synthetase (GLUL; clone D2O3F; Cell Signaling Technology, Cat. No. 27857T), mouse monoclonal anti-GLUL (clone GT1055; Thermo Fisher Scientific, Cat. No. MA5-27749), and rabbit polyclonal anti-CRX (Thermo Fisher Scientific, Cat. No. PA5-32182).

Following primary antibody incubation, sections were washed three times with TBST for 5 min each and incubated with appropriate fluorophore-conjugated secondary antibodies diluted in blocking buffer for 1 h at RT in the dark. Secondary antibodies included Alexa Fluor 488-conjugated goat anti-rabbit IgG (H+L), cross-adsorbed (Invitrogen, Thermo Fisher Scientific, Cat. No. A11008); Alexa Fluor 594-conjugated goat anti-mouse IgG (H+L) (Invitrogen, Thermo Fisher Scientific, Cat. No. A11005); and Alexa Fluor 647-conjugated donkey anti-goat IgG (H+L), cross-adsorbed (Invitrogen, Thermo Fisher Scientific, Cat. No. A21447). When indicated, Alexa Fluor 594-conjugated peanut agglutinin (PNA) from Arachis hypogaea (Invitrogen, Thermo Fisher Scientific, Cat. No. L32459) was used to label cone photoreceptor-associated structures.

For nuclear counterstaining, sections were incubated with Hoechst 33258 pentahydrate (Molecular Probes, Thermo Fisher Scientific,; Cat. No. H3569) at 1 μg/mL in PBS for 5 min at RT in the dark, followed by three washes with TBST for 5 min each. Finally, sections were mounted using VECTASHIELD PLUS antifade mounting medium (Vector Laboratories, Cat. No. H-1900), coverslipped using Epredia coverslips (Epredia, Kalamazoo, MI, USA; Cat. No. 102222), and imaged using a Leica THUNDER fluorescence microscope.

Day 18 Slides presented in Fig. S1 were sectioned, stained, and imaged by iHisto Histopathology Services (Salem, MA).

### RNA-sequencing

1-5 organoids to have an adequate mass of RNA were crushed by pipetting up and down in 1 mL Trizol Reagent in 1.5 mL tubes. 200 μL of chloroform was added and vortexed, sat at 10 minutes RT and then spun down at 12000 g for 15 minutes at 4 C. The upper layer of 500 μL of supernatant was transferred to new 1.5 mL tubes with 500 μL of ice-cold isopropanol, and was also let sit for 10 minutes at room temperature. Then the tubes were spun at 12000 g for 10 minutes at 4 C. All supernatants were removed and a RNA pellet was formed at the bottom. 75% Ethanol was added to each tube and then spun down at 7500 g for 5 minutes at 4 Celsius. Supernatant was discarded and fully dried, and pellet was resuspended in 30 μL of UltraPure Distilled Water. Samples were then sent to sequencing through Plasmidsaurus. RNA sequencing was conducted by Plasmidsaurus using a 3′-end counting method on the Illumina NovaSeq X Plus platform. Gene-level expression quantification and differential expression analyses were carried out using the Plasmidsaurus RNA-seq analysis pipeline with the Ensembl human reference genome (GRCh38; assembly accession GCA_000001405.29). Data visualization was performed using the Plasmidsaurus analysis platform.

### VEGFA ELISA

50 μL of spent media of the final day organoid was diluted in 50 μL of assay diluent of the Mouse VEGF-A ELISA Kit (Cat. No. BMS619-2). The rest of the protocol was followed exactly to the Invitrogen protocol.

## Acknowledgement

The mouse strain used for this research project, ES Parental cell line E14Tg2a.4, RRID:MMRRC_015890-UCD, was obtained from the Mutant Mouse Resource and Research Center (MMRRC) at University of California at Davis, an NIH-funded strain repository, and was donated to the MMRRC by BayGenomics, BayGenomics Consortium.

This research was supported by National Eye Institute/National Institute of Health grant number R01EY035701 to CS, and by Massachusetts Lions Eye Research Fund, Inc. grants to CS.

---

**Figure S1.**
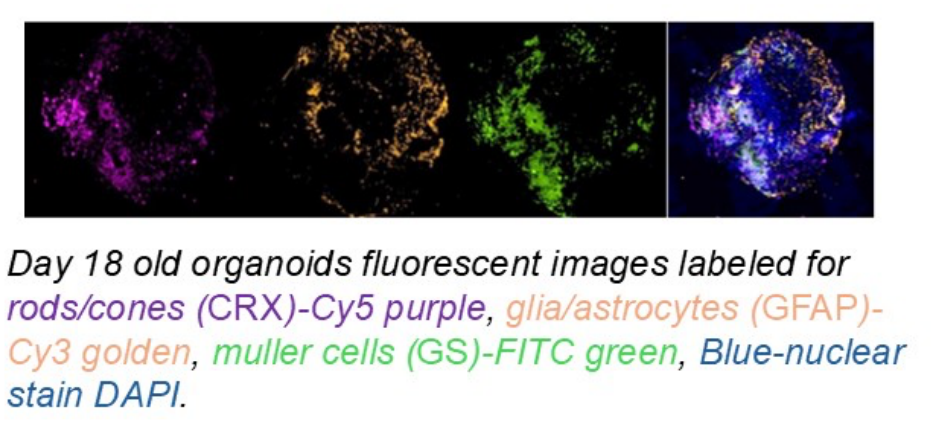
Day18 organoids, closer to the end of retinogenesis, labeled positive for photoreceptors (CRX) and glial cells (GFAP, GS). Legends: CRX- (Photoreceptors), GS-glutamine synthetase (Müller cells), GFAP-Glial fibrillary acidic protein (Glial cell marker), DAPI-nuclear stain.

